# Non-neuronal Ionotropic Receptors detect a mating-transferred polyamine derivative to stimulate oviposition in a destructive fly

**DOI:** 10.64898/2026.12.23.775073

**Authors:** Yuanyuan Peng, Bao Dong, Xinyu Lan, Xitao Yang, Hongfei Li, Fu Cao, Shifan Li, Richard Benton, Yoonseong Park, Jinjun Wang, Hongbo Jiang

## Abstract

Across the animal kingdom, male seminal fluid transferred during mating has diverse behavioral and physiological effects on females. In insects, one of the most prominent consequences of mating is the stimulation of oviposition, but the specific cues and reception mechanisms underlying this process remain unknown in most species. Here, we delineate a polyamine derivative–Ionotropic Receptor (IR) signaling system that stimulates post-mating oviposition in the destructive tephritid fly *Bactrocera dorsalis*. We identified N-Acetylputrescine as a component of seminal fluid that is transferred to the female reproductive tract during mating, and which is both necessary and sufficient for stimulating oviposition. N-Acetylputrescine detection is mediated by the chemosensory receptors IR85a and IR25a, which are expressed in non-neuronal cells lining the female reproductive tract and required for mating-stimulated oviposition. Our findings reveal that polyamine-related compounds – widely found in animal seminal fluid, with roles in aiding sperm motility – also serve a signaling function through non-neuronally-expressed chemoreceptors to control post-mating female behaviors.

## Introduction

The transfer of seminal fluid from males to females during mating has long been recognized to have impact beyond simple delivery of sperm for fertilization (1). Seminal fluid contains a complex mixture of proteins, peptides and small molecules that have numerous influences on female post-mating physiology and behavior (1, 2). In mammals, seminal fluid signals can modulate ovulation (e.g. by nerve growth factor (3)), stimulate immune adaptations in the female reproductive tract (FRT) (e.g. by transforming growth factor-β (4)), and even influence embryonic development and implantation (1, 5).

Insects provide powerful models for dissecting the molecular basis of seminal signal transmission. Beyond sperm, insect seminal fluid contains secretions from the male accessory gland (MAG) (6). During mating, MAG fluids are transferred to female reproductive tissues and influence female physiology and behavior, notably the stimulation of oviposition (7, 8). Mating-stimulated oviposition is best-understood in *Drosophila melanogaster*, where the MAG-secreted Sex Peptide (SP) is transferred to the female during mating and activates the Sex Peptide receptor (SPR) (9), a G protein-coupled receptor expression in specific neurons innervating the FRT (10, 11). In *Anopheles gambia*e, 20-hydroxyecdysone (20E) and 3-dehydro-20E (3D20E) secreted by the MAG are transferred to the FRT during mating to regulate oviposition, through an as-yet unknown receptor (12–15). However, these two systems each appear to be restricted to specific insect lineages (14, 16), leaving open the question of what signaling pathways mediate mating-stimulated oviposition in other insect species.

Tephritid flies (Tephritidae family) include numerous invasive species that infest a wide range of fruit crops, causing extensive economic damage to global fruit industry (17). It has been well documented that the MAG fluids increase oviposition or change physiological states in species such as the Mediterranean fruit fly (*Ceratitis capitata*) (18), the Queensland fruit fly (*Bactrocera tryoni*) (19), the South American fruit fly (*Anastrepha fraterculus*) (20) and the oriental fruit fly (*Bactrocera dorsalis*) (Fig. 1B). However, the identity of the active components in these MAG fluids remains unknown. Given the relatively large size and easily-obtained MAG fluids, tephritid flies are ideal models for the exploration of uncovered signaling molecules inducing post-mating oviposition in insects. *B. dorsalis* is one of the most destructive, widely distributed, and damaging tephritid pests worldwide (21). Here, we discovered that N-Acetylputrescine is secreted by the MAG and activates non-neuronally-expressed IRs in the FRT to stimulate post-mating oviposition.

**Figure 1.**
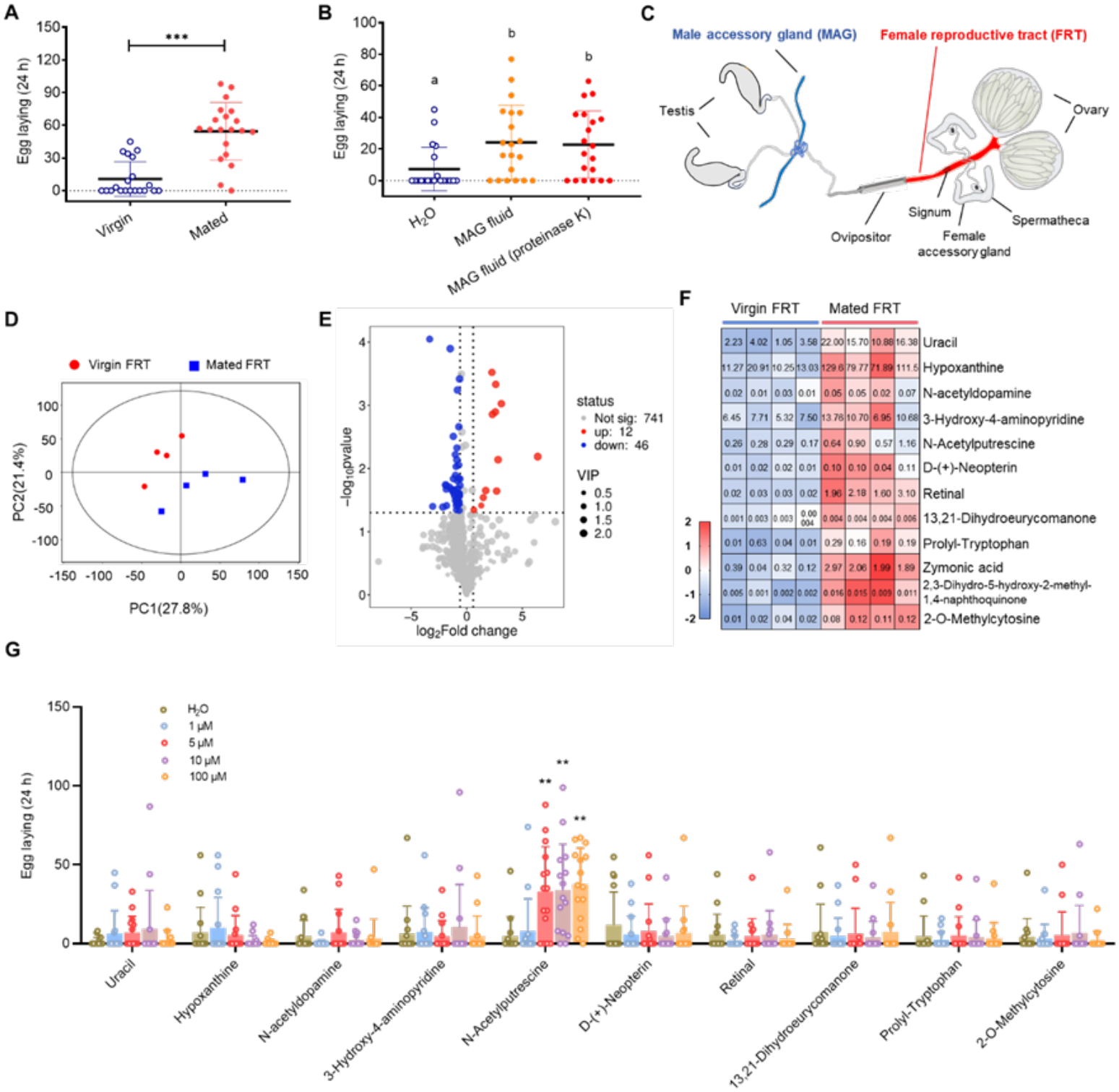
Oviposition is stimulated by N-Acetylputrescine in *B. dorsalis*. (A) Number of eggs laid per female within 24 h after mating in mated females while the same time duration in virgin females. Data are presented as mean ± SD (*n* = 20 females per group). Statistical significance was assessed using Student’s *t*-test (\*\*\**P* < 0.001). (B) The number of eggs laid by virgin females injected with proteinase K-treated MAG fluids, non-treated MAG fluids, or H_2_O (control). Data are presented as mean ± SD (*n* = 20 females per group). Differences among the three groups were assessed by one-way ANOVA followed by Tukey’s post hoc test for pairwise comparisons. Groups sharing the same letter are not significantly different (*P* > 0.05), whereas groups with different letters differ significantly (*P* < 0.05). (C) The male and female reproductive systems of *B. dorsalis* during mating. The tissue parts in blue and red color were dissected as the MAG and the FRT for the metabolomic analysis. (D) Principal component analysis (PCA) of metabolomic profiles from virgin FRTs (*n* = 4) and mated FRTs (90 min post-mating, *n* = 4).

## Results

### A non-protein signal in MAG fluid stimulates post-mating oviposition

We first confirmed that mating significantly elevated oviposition in *B. dorsalis* (Fig. 1A), suggesting that post-mating oviposition is stimulated by one or more male-derived factors. To test whether MAG fluids alone are sufficient to stimulate this effect, we injected untreated MAG fluids into virgin females. This treatment significantly increased oviposition compared to control females (Fig. 1B). We were unable to identify an SP ortholog in the *B. dorsalis* genome (22), so to test whether another protein component might fulfil an analogous function, we treated MAG fluid with proteinase K. Protein-depleted fluids exhibit no reduction in bioactivity compared to the untreated MAG fluids (Fig. 1B). We also tested whether 20E acts as the bioactive small molecule in *B. dorsalis* MAG fluids, as in mosquitoes, but injection of this chemical into virgin females did not significantly increase egg production (Fig. S1). Thus, these results suggest that the post-mating oviposition response in *B. dorsalis* is mediated by a novel type of small molecule signal.

Each symbol represents an individual biological replicate. See Table S1 for PCA model parameters. (E) Volcano plots of differential metabolites between virgin and mated FRTs. Differentially abundant metabolites were identified with fold-change > 1.5, VIP > 1, and *P* < 0.05. Red and blue dots denote more abundant and less abundant in mated FRT, while gray dots mean no significant difference. (F) Heatmap of Z-score normalized relative abundance of the 12 candidate metabolites in virgin and mated FRTs. These metabolites were selected from the upregulated metabolites in Fig. 1E. The numerical values within each box represent the original relative abundance of the corresponding metabolite in each sample. Red and blue indicate higher and lower relative abundance, respectively. (G) Egg laying following separate injection of 10 commercially available candidate metabolites into virgin females. Each compound was injected at four doses (1, 5, 10, and 100 μM; *n* = 20 per group), with H_2_O as control. Data are presented as mean ± SD. For each compound, differences among doses and the H_2_O control were assessed by one-way ANOVA followed by Dunnett’s post hoc test (\*\**P* < 0.01).

### N-Acetylputrescine stimulates oviposition

During mating, the male genitalia of *B. dorsalis* is inserted into the FRT and excretes semen including sperm and MAG fluids (Fig. 1C and S2). To identify the bioactive, non-protein components transferred from the MAG to the FRT, we performed untargeted metabolomics analyses of the FRT before and after mating, as well as the MAG itself. After preprocessing and quality filtering, 691 metabolites were putatively identified via MS² based qualitative analysis (Data set 1). Unsupervised PCA revealed a clear separation between virgin and mated FRT groups (Fig. 1D), with all samples within the 95% confidence ellipse and replicates tightly clustered (cumulative R²X = 0.642), confirming the high reproducibility of the metabolomic dataset. Among these metabolites, 12 metabolites were upregulated and 46 metabolites were downregulated in the mated FRT (Fig. 1E). The Z-score normalized heatmap confirmed that all 12 metabolites enriched in the FRT of mated females were more abundant than in virgin FRT (Fig. 1F). All 12 metabolites were also detected in the MAG metabolome, suggesting that they are candidate factors that stimulate oviposition. Ten of these compounds were commercially available and tested by injection into virgin females at a range of doses and the number of eggs laid was counted after 24 h. N-Acetylputrescine (N-AP) significantly stimulated oviposition at 5 μM, 10 μM and 100 μM, but not at 1 μM (Fig. 1G). In contrast, none of the other nine compounds showed activity at any concentration tested (Fig. 1G). Thus, N-AP is the only bioactive component among the tested candidates capable of stimulating oviposition in virgin females.

### N-Acetylputrescine transferred to FRT stimulates post-mating oviposition

We next quantified the amounts of N-AP in the MAG and FRT before and after mating using liquid chromatography. We observed a significant decrease of N-Acetylputrescine in the MAG (0.24 ng/fly) and a significant increase in the FRT (0.15 ng/fly) after mating (Fig. 2A and B). These results suggest that ∼0.2 ng of N-AP are transferred from a male to a female during mating, representing a ∼24 fold increase.

**Figure 2.**
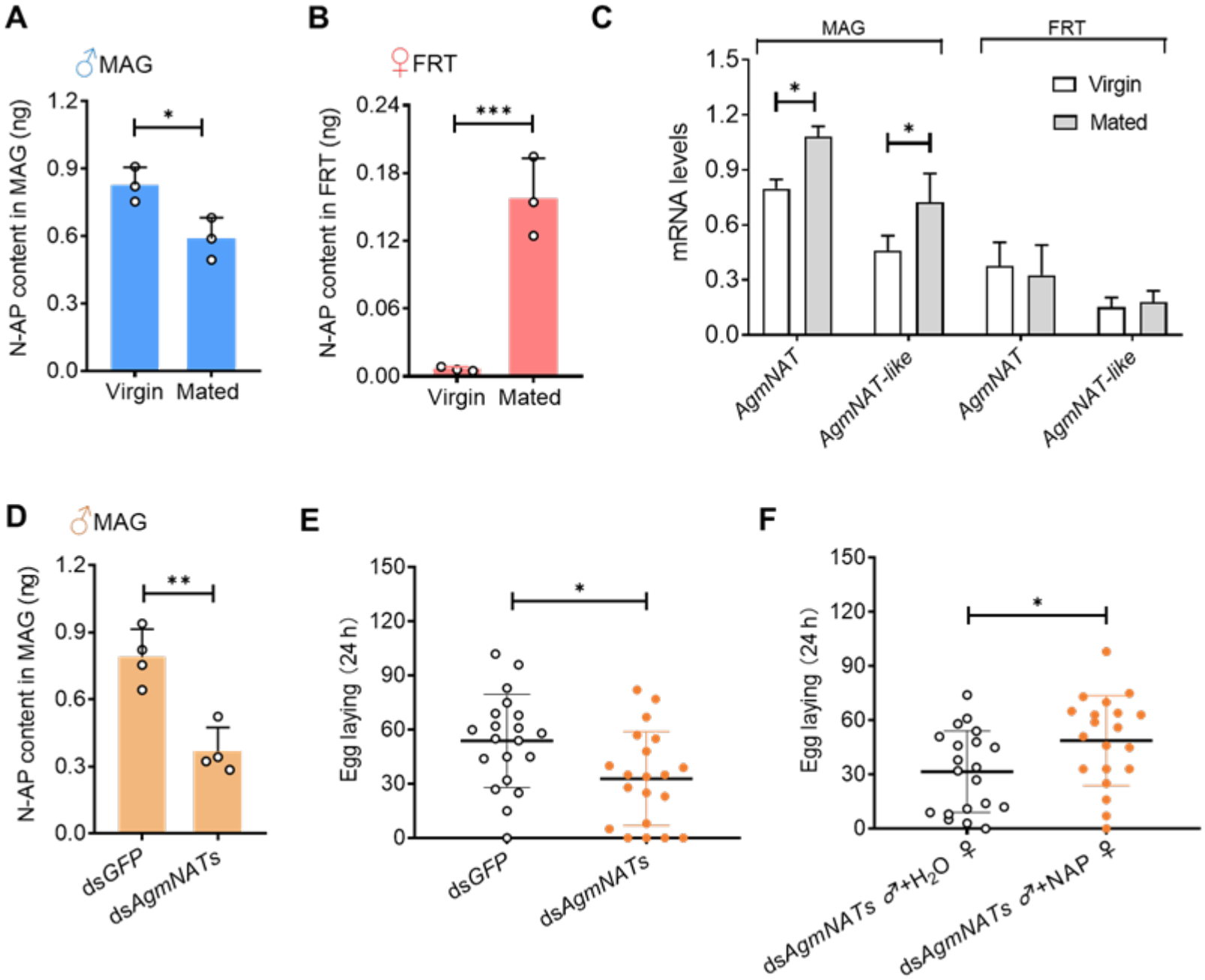
MAG derived N-Acetylputrescine is necessary for stimulation of female oviposition. (A) The quantity of N-Acetylputrescine in the MAG before and after mating was measured by UHPLC. (B) The quantity of N-Acetylputrescine in the FRT before and after mating. For (A) and (B), three biological replicates were analyzed, with each sample consisting of 120 flies. The ordinate (y-axis) represents the concentration of N-Acetylputrescine of MAG/FRT in per fly. (C) mRNA levels of AgmNATs in the MAG and FRT before and after mating. Four biological replicates were analyzed, with each sample consisting of 80 flies. (D) N-Acetylputrescine content after RNAi of both AgmNAT and AgmNAT-like in male adults (4 biological replicates with each sample consisting of 120 flies). (E) the egg number of individual female laid within 24 h after mating with the AgmNAT/AgmNAT-like-silenced males (n = 20). (F) Number of eggs laid by females injected with N-AP or H2O after mating with males subjected to simultaneous RNAi of AgmNAT and AgmNAT-like, n = 20. Data are presented as mean ± SD. All statistical comparisons were performed using Student’s t-test with significance levels set at *P < 0.05, **P < 0.01 and ***P < 0.001.

To determine whether N - AP synthesis in the MAG is required for the post - mating oviposition response in females, we first sought candidate biosynthetic enzymes for this compound. N-Acetylputrescine is a polyamine acetylation product derived from putrescine via N-acetyltransferase (23). Agmatine N-acetyltransferase (AgmNAT) has been established as the key enzyme catalyzing this conversion (24). There are two *AgmNAT* paralogs in the *B. dorsalis* genome, *AgmNAT* and *AgmNAT-like*; the former exhibits putrescine N-acetyltransferase activity in vitro (24).

Analysis of *AgmNAT* or *AgmNAT - like* expression revealed that both genes were significantly upregulated in the MAG, but not in the FRT, after mating (Fig. 2C). This transcriptional upregulation might reflect a need for males to replenish their levels of N-AP after its transfer to females. RNA interference (RNAi) of either *AgmNAT* or *AgmNAT-like* gene in males did not significantly affect the N-AP levels in the MAG or oviposition of female with which they were mated (Fig. S3A-C). However, combined RNAi significantly reduced N-AP content in the MAG to 47% of that in control (GFP) RNAi (Fig. 2D). To assess the metabolic specificity of the RNAi treatment, we also quantified the other three N-acetylated amines identified in the MAG. No significant changes were detected in the levels of N-acetyldopamine, N-acetylcadaverine, or N-acetylhistamine following simultaneous knockdown of both *AgmNAT* and *AgmNAT-like* gene (Fig. S3D). Importantly, females mated with these double-knockdown males laid significantly fewer eggs, with a reduction of 43% compared to the control (Fig. 2E). To further determine whether the reduced oviposition was attributable to N-AP deficiency, we performed a rescue experiment by injecting N-AP or H_2_O into females mated with *AgmNAT* and *AgmNAT-like* double-knockdown males. Females injected with N-AP laid significantly more eggs than those injected with H_2_O (Fig. 2F). Supplementation with N-AP thus rescued the impaired oviposition response caused by the simultaneous knockdown of both genes in males. These results suggest that N- AP synthesized in the MAG influences female oviposition. Together, these results demonstrate that N-AP in the MAG is transferred to the FRT during mating and critical for the post-mating oviposition response in females.

### N-Acetylputrescine is recognized by IR85a+IR25a

We next sought the receptors for N-Acetylputrescine in the FRT. In the chemosensory systems of other insects, polyamines are detected by Ionotropic Receptors (IRs) (25–28). We therefore surveyed expression of IRs in the FRT by bulk RNA-sequencing (Table S1). Of the 65 IR genes annotated in the *B. dorsalis* genome (29), only three were expressed in the FRT: *IR25a* (encoding an IR co-receptor (30)), *IR94e.5* and *IR85a* (Fig. S4A). Notably, while the former two receptor were detected in many tissues, strong expression of *IR85a* was restricted to the FRT (Fig. S4B and D).

To investigate the function of these IRs, we co-expressed IR85a or IR94e.5 together with IR25a in HEK293 cell. In cells expressing IR85a+IR25a, 10 μM N-AP evoked a robust calcium fluorescence increase, whereas the solvent (H₂O) alone had no effect. By contrast, cells expressing IR94e.5+IR25a showed no response to either N-AP or H₂O (Fig. 3A and B, Fig. S5A). Dose response assays revealed that IR85a+IR25a responded to N - AP in a concentration-dependent manner with an EC_50_ of ∼0.25 μM, whereas neither IR94e.5+IR25a nor IR85a alone exhibited responses at any concentration tested (Fig. 3C). We also assessed three gustatory receptors (31) (GR32a, GR28b, GR64e) detected in the FRT transcriptome, but none exhibited calcium responses to N-AP in HEK293 cells (Fig. S5B and C).

**Figure 3.**
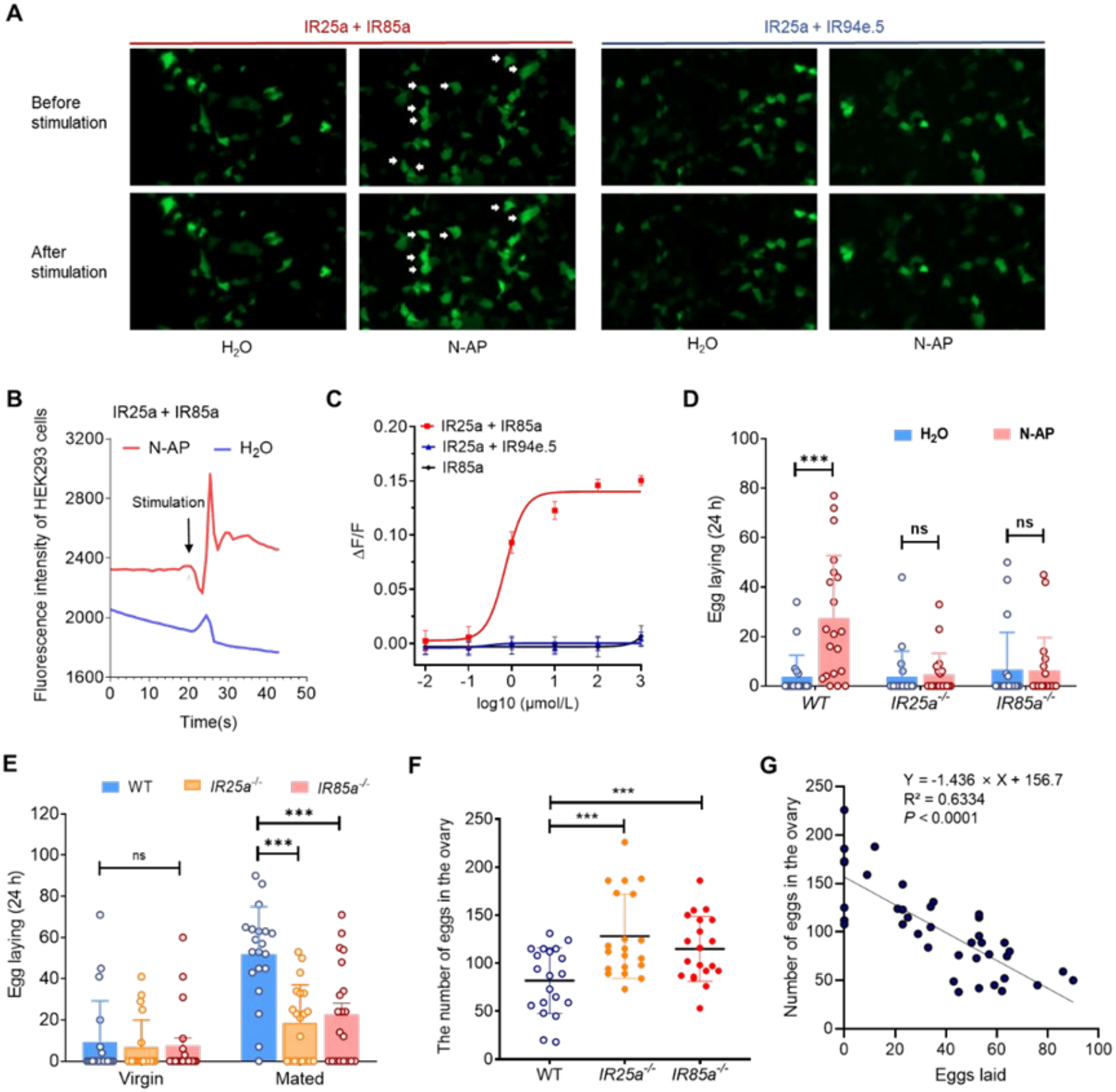
IR85a/IR25a mediate N-Acetylputrescine-detection in vitro and mating-stimulated oviposition in *B. dorsalis*. (A) Representative fluorescence images of HEK293 cells expressing the indicated IR combinations, acquired under 488 nm excitation before and after stimulation of N-Acetylputrescine at 10 μM or H_2_O (solvent). The white arrow indicates the cells with significant changes in fluorescence intensity. (B) Calcium ion imaging response in the HEK cells co-expressing IR25a and IR85a activated by 10 μM N-Acetylputrescine, H_2_O as a control. Fluorescence signals were measured from at least six cells and are presented as mean values. (C) Dose-response curves of HEK293 cells expressing IR25a + IR85a, IR25a + IR94e.5 and IR85a alone in response to N-Acetylputrescine. Data are presented as mean ± SD from three independent biological replicates, with at least six cells per replicate. (D) The effects of 5 μM N-Acetylputrescine injections on the oviposition in the virgin female mutants. Data are presented as mean ± SD (*n* = 20 females per group). Statistical significance was assessed using an independent-samples Student’s *t*-test (\*\**P* < 0.01). (E) Oviposition of virgin females and females mated with WT males across the three genotypes within 24 h. Data are presented as mean ± SD (*n* = 20 females per group). Differences among groups were assessed by one-way ANOVA followed by Dunnett’s post hoc test versus the WT control (\*\*\**P* < 0.001). (F) Number of eggs in the ovary after ovulation. Data are presented as mean ± SD (*n* = 20 females per group). Differences among groups were assessed by one-way ANOVA followed by Dunnett’s post hoc test versus the WT control (\*\*\**P* < 0.001). (G) Correlation analysis between oviposition and ovarian egg retention. Data were derived from the same individuals shown in Fig. 3F and G (*n* = 20 per genotype). The solid line indicates the linear regression trend for all individuals combined. Linear regression with F-test for slope significance.

### N-Acetylputrescine failed to stimulate oviposition in null mutants of *IR25a* and *IR85a*

To test the function of *IR25a* and *IR85a* in vivo, we generated null mutants for both genes using CRISPR/Cas9 (Fig. S6). Mutant alleles were backcrossed to wild-type animals for four generations to help unify the genetic background and eliminate any off-target mutations; homozygous mutants were obtained by intercrossing heterozygous siblings in the fifth generation. These mutants exhibited similar hatching, pupation and eclosion rates compared to wild-type controls (Fig. S7A–C). Moreover, the mutants showed no significant difference in adult survivorship (Fig. S7D), and no overt developmental or behavioral defects. We also examined the general olfactory physiological function of these mutants by electroantennogram recordings upon stimulation with volatiles from the oviposition substrate, but detected no significant differences in responsiveness between mutants and wild-type females (Fig. S7E).

We next injected N-Acetylputrescine into virgin females of both mutant lines, and monitored egg-laying. The increased egg production of wild-type females upon N-Acetylputrescine injection was not observed in both IR25a and IR85a mutants (Fig. 3D), consistent with a role in mediating N-Acetylputrescine detection in vivo. To investigate whether these receptors are required for mating-stimulated oviposition under natural conditions, virgin females of each genotype (wild-type, *IR25a* mutants, and *IR85a* mutants) were crossed with wild-type males. No significant differences in oviposition were observed among virgin females of the three genotypes (Fig. 3E). Oviposition of individual flies was then recorded over 24 h, followed by ovarian dissection for quantifying the number of retained mature eggs. Mutant females laid fewer eggs and retained more mature eggs than controls (Fig. 3E and F). Linear regression revealed a significant negative correlation between eggs laid and retained (Fig. 3G), indicating that the oviposition defect reflects failed egg deposition rather than impaired egg production. Oviposition rates of reciprocal crosses (mutant males × wild - type females) were indistinguishable from controls (Fig. S7F), confirming the female - specific nature of the phenotype.

### IR25a and IR85a are co-expressed in non-neuronal cells

Finally, we analyzed the expression of *IR85a* and *IR85a* in the FRT by double RNA fluorescence in situ hybridization (FISH). Both genes were expressed exclusively in the same cells surrounding the FRT in a region known as the signum (Fig. 4A). The signum is a pair of transparent sclerites located in the central region of the oviduct of *B. dorsalis* (Fig. 4B and C). Although this structure has been described in various species of Tephritidae, its biological function is unknown. To validate these signals we repeated the RNA FISH on the mutant lines, confirming specific loss of transcript detection in the corresponding mutant (Fig. 4D and E).

**Figure 4.**
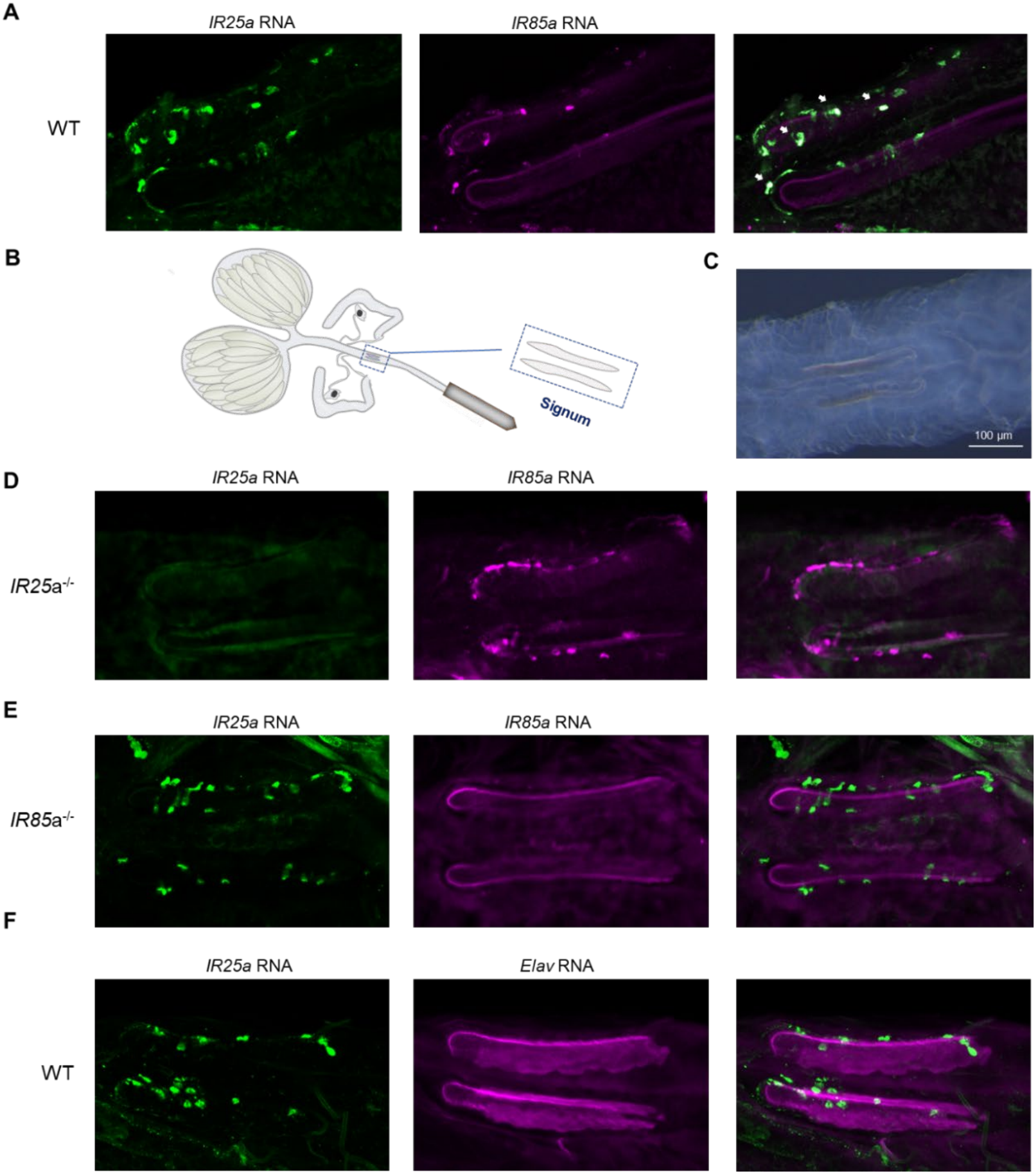
HCR RNA-FISH analysis of *IR25a* and *IR85a* in the FRT. (A) HCR RNA-FISH showing co-expression of *IR25a* and *IR85a* in cells surrounding the signum. (B) Diagram showing the position of the signum. (C) Bright-field micrograph of the signum. (D) HCR RNA-FISH analysis of *IR25a* and *IR85a* expression in *IR25a* mutants. (E) HCR RNA-FISH analysis of *IR25a* and *IR85*a expression in *IR85a* mutants. (F) HCR RNA FISH showing co-expression of *IR25a* and *Elav* in cells surrounding the signum.

The expression of *IR25a* and *IR85a* in cell of the signum was intriguing, as all known functions of IRs in insects occur in neurons (32–35). To examine the nature of the *IR25a*-expressing cells in the signum, we performed co-labeling of *IR25a* with transcripts of the well-established insect neuronal marker *Elav* (Fig. 4F), as well as immunohistochemistry for a battery of other neuronal markers (anti-HRP, anti-Synapsin, anti-Futsch (Fig. S8). *IR25a*-positive cells were not labeled by any of these neuronal markers, indicating that these signum cells are very likely non-neuronal.

## Discussion

In this work, we have discovered a seminal fluid polyamine derivative–IR signaling system that stimulates post-mating oviposition in the destructive tephritid fly *B. dorsalis* (Fig. 5). The implication of a polyamine derivative in such a role is striking, as related chemicals, including putrescine, spermine, and spermidine, are widely present at high concentrations in seminal fluid across animals (36). Previous studies have mainly implicated these molecules in male reproductive functions, including maintaining sperm motility and viability, protecting sperm from oxidative stress, stabilizing chromatin, and supporting capacitation and fertilization (37). Acetylated polyamines and related amines, such as N-Acetylputrescine and N-Acetylhistamine, are also widespread in seminal fluid, but their functions have remained largely uncharacterized (38). Our study therefore assigns a signaling role to this understudied class of seminal molecules, and begs the question of whether some of these play analogous signaling functions in other animals.

**Figure 5.**
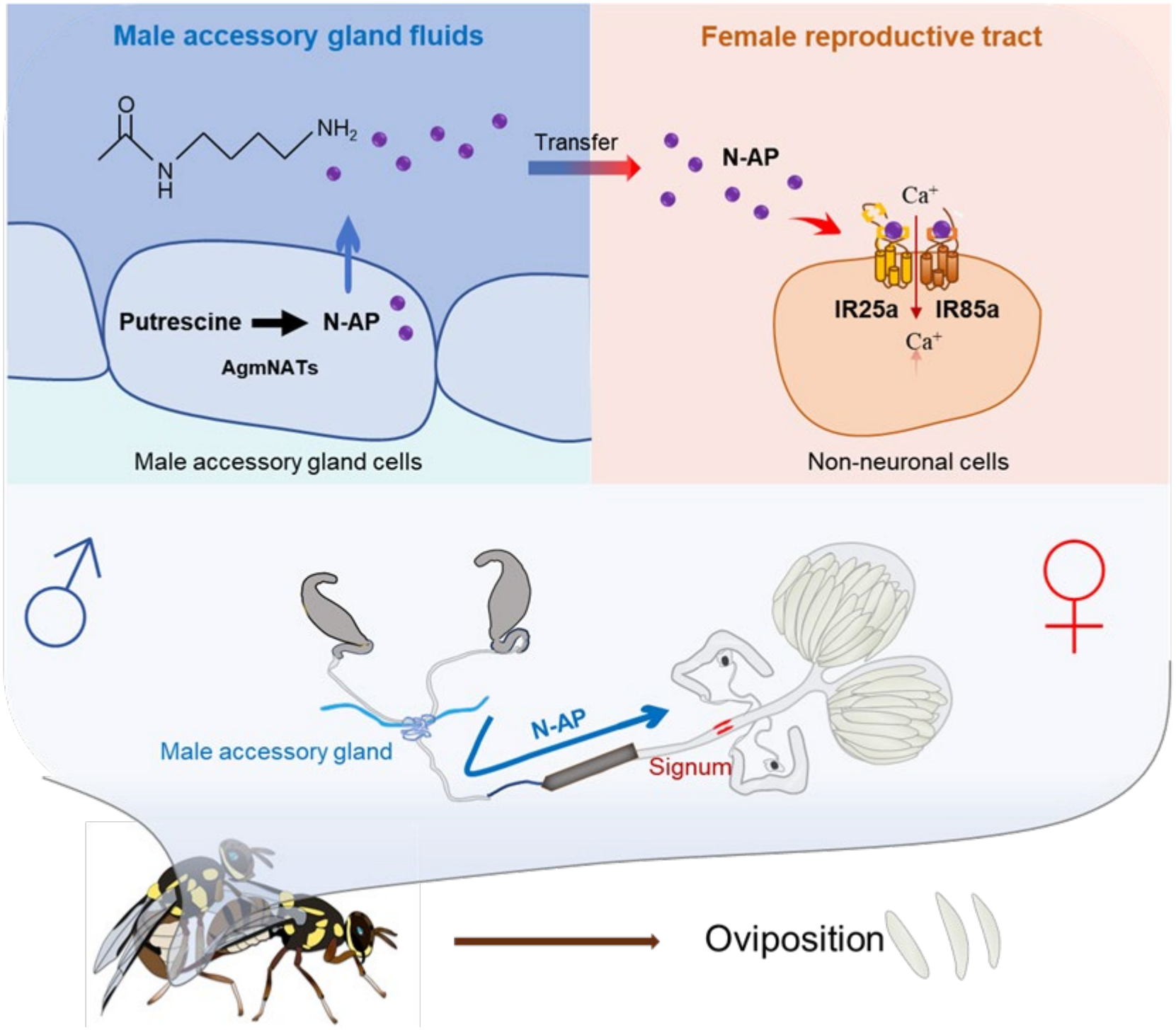
Model for the role of N-Acetylputrescine-stimulated oviposition in *B. dorsalis*.

A notable feature of mating-stimulated oviposition control is the diversity of signaling mechanisms. In *D. melanogaster*, the MAG-derived SP activates SPR in specific neurons innervating the FRT, representing a neuronal GPCR-based mechanism (10). In *A. gambiae*, the steroid hormone 20E and its derivative 3D20E are transferred to the FRT and regulate oviposition, although the receptor remains unknown (13). In contrast, the N-Acetylputrescine–IR85a/IR25a system in *B. dorsalis* operates through a non-neuronal ionotropic receptor mechanism. Thus these three systems differ in signal molecule (peptide vs. steroid vs. polyamine derivative), receptor type (metabotropic receptor vs. unknown (but potentially a nuclear hormone receptor) vs. ligand-gated ion channel), and target cell type (neurons vs. unknown vs. non-neuronal cells). The SP/SPR pathway appears restricted to drosophilid and closely-related species (15), and the 20E pathway might also be specific to mosquitoes (14). Although the conservation of this specific N-Acetylputrescine–IR pathway remains to be determined, its individual components are not restricted to *B. dorsalis*. As described above, polyamine derivatives are widespread in seminal fluid, including *D. melanogaster* (38), and a growing number of studies report IRs expressed in the female reproductive system (39, 40). Indeed, the *D. melanogaster* IR85a ortholog is expressed in the female reproductive system, with enrichment in the spermatheca (41). These observations hint at this signaling mechanism being conserved beyond *B. dorsalis*, although future comparative studies across insects will be necessary to assess this possibility.

The expression of *IR85a* and *IR25a* in apparently non-neuronal cells in the FRT of *B. dorsalis* is intriguing. To date, all known IR-mediated signaling pathways in insects are in environmental sensory detection by neurons (34, 42–44). The non-neuronal expression therefore points to a previously unrecognized mode of IR function. Little is known about the non-neuronal signum-surrounding cells, but they have secretory features, including abundant rough endoplasmic reticulum and secretory vesicles (45); interestingly, analogous secretory cells in other insects modulate oviduct contraction and egg progression (46). We therefore suggest that N-Acetylputrescine recognition by IR85a/IR25a in these cells triggers a cellular response leading to oviduct motility and egg deposition (Fig. 5). One possible mechanism involves Ca²⁺-dependent signaling. Insect IRs form ligand-gated cation channels, and some IR complexes can conduct Ca²⁺ (47), although whether the *B. dorsalis* IR85a/IR25a complex directly mediates Ca²⁺ influx remains unknown. Ca²⁺elevation in signum-surrounding cells could activate calmodulin/CaMKII signaling and promote the release of a paracrine mediator, which may subsequently stimulate oviduct muscle contraction directly or through local neurons. This model is consistent with evidence for Ca² ⁺ -dependent regulation of reproductive processes and oviduct contractility in insects (48–52). While the precise cellular response downstream of IR85a/IR25a awaits future work, it is interesting to note that transcriptomic and in situ analyses point to expression of various insect chemosensory receptor genes in internal tissues (29, 39, 53), raising the possibility that non-neuronal chemosensory receptor expression underlies diverse physiological and/or behavioral roles.

Finally, while we have assigned a role to one seminal fluid chemical and its cognate receptor in regulating mating-stimulated oviposition, the plethora of other chemicals secreted by the MAG – and the expression of other chemosensory receptors in the FRT – should stimulate future efforts to further explore the chemical communication mechanisms that occur directly between male and female reproductive systems during mating.

## Materials and Methods

### Insects and sample preparation

The laboratory colony of *B. dorsalis* initially collected from the populations in Hainan Province, China and was maintained at 27 °C and 70% relative humidity, with a 14-h photoperiod. The insects were maintained with artificial diets at the larval and adult stages. For collection of MAG fluids, the dissected MAGs in Eppendorf tubes were shredded with micro-dissecting scissors and centrifuged for collection of the supernatant.

### Untargeted metabolomics

To determine the optimal sampling time point, we first examined natural mating durations, which varied substantially from ∼1 to 16 h (Fig. S9A). Despite this variation, females mated for 90 min laid similar numbers of eggs and showed similar hatching rates compared to those with longer mating durations (Fig. S9B-C). Therefore, 90 min after mating was chosen as the sampling time point, ensuring complete transfer of MAG fluids while avoiding metabolic changes associated with excessively long copulation. Pre-mating MAGs, as well as pre-mating and post-mating FRTs, were prepared for untargeted metabolomic analysis. Each group of FRT samples consisted of four biological replicates comprising the tissues from 120 flies. The samples of MAGs consisted of six biological replicates comprising tissue from 200 flies. Mating was allowed to continue for exactly 90 min to ensure complete MAG fluids transfer from males to females and to avoid metabolic changes that take place within themselves in females/males caused by excessively long copulation times. The samples were analyzed using LC-MS/MS with a Vanquish UHPLC system (Thermo Fisher Scientific) equipped with a Waters ACQUITY UPLC BEH amide column and coupled to an Orbitrap Exploris 120 mass spectrometer (Thermo Fisher Scientific).

Multivariate analysis of the data was performed using SIMCA software (V16.0.2, Sartorius Stedim Data Analytics AB, Umea, Sweden), including principal component analysis (PCA) and orthogonal projections to latent structures-discriminant analysis (OPLS-DA). Metabolites differing in the abundances in the FRT before and after mating were screened based on the statistical analysis of unit variables and multivariate variables. Based on the calibration standards, the quantities in different samples were compared using Student’s t-test (*P* < 0.05), fold change > 1.5 and the variable importance in the projection (VIP) of the first principal component in the orthogonal partial least squares discriminant analysis (OPLS-DA) model (> 1).

### Oviposition assay

MAG fluids, homogenates of the dissected MAG, was divided into two portions, one of which was incubated with 0.5 μl proteinase K (50 μg/ml, Roche) at 37°C for 30 min to digest the protein components. For the assays to measure the activities for oviposition stimulation, we injected 400 nl of MAG fluids (with or without proteinase digestion) or metabolites into the posterior end of the abdomen of 9 day-old virgin females. Then, individual flies were placed in the cages with orange juice as the oviposition medium. The number of eggs laid by each female within 24 h was recorded (*n* = 20). For the effect assays of the metabolites differing in abundance in the FRT before and after mating, we obtained the commercial compounds and diluted in H_2_O to a concentration of 1, 5, 10, and 100 μM. Uracil (CAS: 66-22-8), Hypoxanthine (CAS: 68-94-0), N-acetyldopamine (CAS: 2494-12-4), 3-Hydroxy-4-aminopyridine (CAS: 52334-53-9), N-Acetylputrescine (CAS: 5699-41-2), D-(+)-Neopterin (CAS: 2009-64-5), 2’-O-Methylcytidine (CAS: 2140-72-9), and 13,21-Dihydroeurycomanone (CAS: 129587-06-0) were purchased from MedChemExpress (MCE, USA). Retinal (CAS: 116-31-4) was obtained from Aladdin (Shanghai, China). Prolyl-Tryptophan (CAS: 35310-39-5) was purchased from Bide Pharmatech (Shanghai, China).

In all mating experiments in this study that measured oviposition after mating, males and females were first allowed to fully interact and mate freely in a large rearing cage. After mating was visually confirmed (by stable copulation posture), the wings of the mating female were carefully grasped with soft silicone forceps, and the mating pair was transferred together to an individual rearing cage (one pair per cage), where mating was continuously observed. Only females whose mating duration exceeded 90 mins were selected for subsequent oviposition counting experiments. In this study, mating lasting more than 90 minutes was considered successful mating, because at this time point the oviposition number and egg hatching rate of females showed no significant difference from those of females with longer mating durations (Figure S9). These strict criteria ensure that only successfully and sufficiently mated females were used for oviposition analysis, thereby excluding mating defects as a confounding factor.

### Quantification of N-Acetylputrescine by UHPLC

FRT and MAG samples were collected before and after mating to quantify the N-Acetylputrescine. Each group comprised three biological replicates, each consisting of pooled tissues from 120 flies. The samples after methanol extraction were then centrifuged (11,000 × g, 4 °C, 15 min) and the clear supernatant was analyzed by UHPLC-MS/MS using a Waters ACQUITY H-class plus UPLC System equipped with a Waters ACQUITY UPLC BEH amide column (2.1 mm × 150 mm, 1.7 μm) coupled to Waters Xevo TQ-XS Triple Quadrupole Mass Spectrometer (Waters, MA, USA). The calibration standards were prepared by serial dilutions of N-Acetylputrescine. The multiple reaction monitoring (MRM) parameters for each of the targeted analytes were optimized, by injecting the standard solutions of the individual analytes directly, into the API source of the mass spectrometer. Waters MassLynx V4.2 Work Station Software was employed for MRM data acquisition and processing. The limits of detection (LOD) and quantification (LOQ) were set based on analyte concentrations that generated peaks with signal-to-noise ratios of 3 and 10. N-acetylhistamine, N-acetyldopamine, and N-acetylcadaverine were also quantified using the same method. Analytical standards of N-acetylputrescine (HY-W342604R), N-acetylhistamine (HY-112175R), N-acetyldopamine (HY-N7493R), and N-acetylcadaverine (HY-101403R) were purchased from MedChemExpress (MCE, USA).

### RNAi

BLAST analysis was performed using the amino acid sequence of D. Melanogaster AgmNAT in the NCBI database to identify homologous genes in *B. dorsalis*. There were two *AgmNATs* in *B. dorsalis*, named *AgmNAT1* and *AgmNAT-like*. The dsRNA of *AgmNAT1* and *AgmNAT2* were synthesized in vitro using the Transcript Aid T7 High Yield Transcription Kit (Thermo Fisher Scientific). The synthesized dsAgmNAT1 and dsAgmNAT2 were mixed a final concentration of 2 μg/μL as ds*AgmNATs*. Next, 500 nL of ds*AgmNATs* was injected into adult male flies at 3, 5 and 7 days of age. At 24 hours after the last dsRNA injection, total RNA was extracted to determine *AgmNATs* silencing efficiency, and the N-Acetylputrescine content of the MAG was determined by UHPLC as described above. Males at 48 h after the last dsRNA injection were mated with virgin females to determine the effect on the number of eggs laid after 24 h.

Rescue assay: After mating with double-knockdown males, females were injected with 400 nL of 5 μM N-acetylputrescine or an equal volume of H₂O. The number of eggs laid by each female was recorded over the subsequent 24 h.

### RNA-seq

FRT of 9-day-old virgin females were collected and each sample contained 80 tissues for a total of four samples. Total RNA was extracted using Trizol (Life Technologies, Carlsbad, CA, USA). The concentration and purity of RNA from each sample were measured using Nanodrop. RNA integrity was assessed by electrophoresis on 1% agarose gels. After mRNA enrichment, mRNA fragmentation, and reverse transcription to synthesize one-strand cDNA, double-strand cDNA was further generated and purified. The purified cDNA was subjected to end repair, addition of A and ligation of the sequencing adaptor. Finally, after PCR amplification and purification, the sequencing library was obtained. After the quality inspection of the library was qualified, the library was sequenced on Illumina platforms. The raw data has been uploaded to the China National Center for Bioinformation (GSA number, CRA023198). Low-quality reads were removed to obtain clean reads. Bowtie2 was used to align the sequencing data with the IRs sequence of *B. dorsalis* to obtain the number of reads corresponding to IRs, and then the FPKM of each gene was calculated according to the length of the gene and the FPKM calculation formula.

### Calcium imaging

Full-length coding sequences of *IR25a*, *IR85a* and *IR94e.5* amplified from the FRT cDNA as templates were cloned into the pGloSensor-IRs-mOrange vector constructed by our own as described previously (29). The construct was transfected into HEK293 cells that were cultured in DMEM/F12 (Thermo Fisher Scientific). Calcium mobility assay was performed as described previously (54).

### HCR™ Gold RNA-FISH

Probe libraries for HCR-FISH were synthesized by Molecular Instruments, based on the sequences for the target genes in *B. dorsalis* (IR25a, IR85a and Elav). Ten-day-old female adults were dissected to isolate the FRT, which was then fixed in 4% paraformaldehyde for 2 h at room temperature. HCR-FISH was performed essentially as described (55). The reproductive tracts were imaged using an inverted confocal microscope (Leica, STELLARIS 5, Germany) equipped with a 40× objective, using fixed imaging settings for consistency across samples. A region of interest covering the entire reproductive tract was selected for observation. IR25a RNA was detected with 488-conjugated amplifiers, while IR85a and Elav transcripts were detected with 647-conjugated amplifiers. The co-localization of the two signals was assessed by overlaying the corresponding channels. Images were captured with ZEN 2.3 SP1 software (Microsoft). All experiments were repeated on independent biological replicates to confirm reproducibility.

### Immunohistochemistry

Mouse anti-Synapsin, mouse anti-Futsch antibody (22C10), and mouse anti-HRP were all purchased from the Developmental Studies Hybridoma Bank (DSHB). The tissues examined were the FRTs and brains of 9-day-old flies. All tissues were processed as whole-mount preparations without sectioning. The experimental procedures followed our previously described methods (56). Primary antibodies were applied at a dilution of 1:50, while the secondary antibody (anti-mouse Alexa Fluor 488) was used at a 1:2000 dilution. For negative controls, parallel samples were incubated under identical conditions but with primary antibody omitted (replaced with PBST). Images were acquired using a confocal microscope (Leica, STELLARIS 5, Germany) and processed with ImageJ software.

### Gene editing

The gRNAs targeting specific exons of IR25a and IR85a were synthesized them using the GeneArt Precision gRNA Synthesis Kit (Thermo Fisher Scientific). For microinjection, a mixture containing both gRNAs and Cas9 protein was prepared at final concentrations of 500 ng/μL each. Fresh eggs were collected and prepared for embryo injection. The injected eggs were then placed in halogenated hydrocarbon oil until the hatchings and those that successfully hatched were transferred to an artificial diet. Mutants were screened as described previously (29).

## Supporting information

Metabolomics

## Author Contributions

H.J. and R.B. designed research; Y.P.^1^, Y.X., X.L., B.D., and L.H. performed research; R.B. and Y.P.^2^ contributed new reagents/analytic tools; Y.P.^1^, B.D., Y.P.^2^ and C.F. analyzed data; J.W., H.J. and R.B. acquired the funding and supervised the study; and Y.P.^1^, H.J., and R.B. wrote the paper.

## Acknowledgments

This study was supported by funding from the National Natural Science Foundation of China (32472554, U21A20222), 111 Project (B18044), and the China Agriculture Research System of MOF and MARA. R.B. was supported by the University of Lausanne, an ERC Advanced Grant (833548) and the Swiss National Science Foundation (310030_219185). We are grateful to Dr. Bill Hansson (Max Planck Institute for Chemical Ecology) for the constructive advice for conducting the oviposition assay and revising the manuscript.

