## Supplementary figures and tables for "Non-neuronal Ionotropic Receptors detect a mating-transferred polyamine derivative to stimulate oviposition in a destructive fly"

Corresponding author: Hongbo Jiang
**Email:** jhb8342@swu.edu.cn


**This PDF file includes:**

Figures S1 to S9
Table S1

### Figures

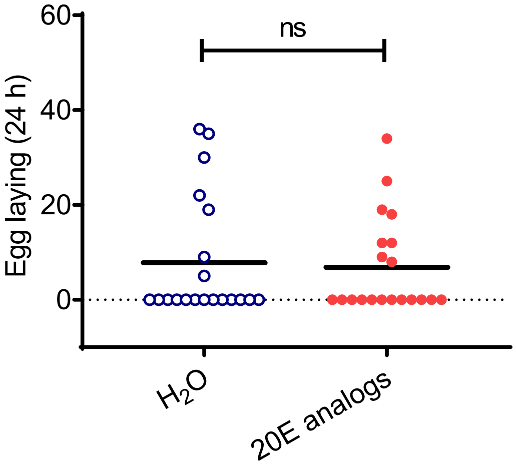


**Figure S1. No effect of egg-laying by virgin females injected with 20E analogs.** Significant differences were analyzed by Student’s $t$ test, $n = 20$.

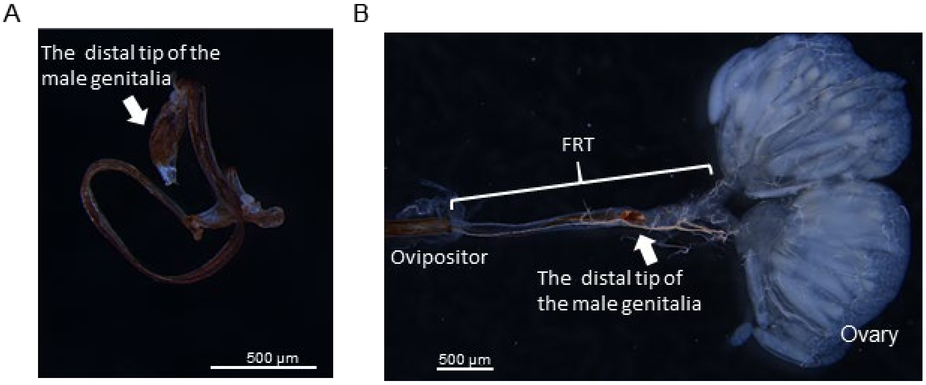


**Figure S2. Physiological characteristics of the sexual organs of *B. dorsalis*.** (A) Male genitalia. (B) Female and male genitalia during mating. The white arrow indicates the distal tip of the male genitalia.

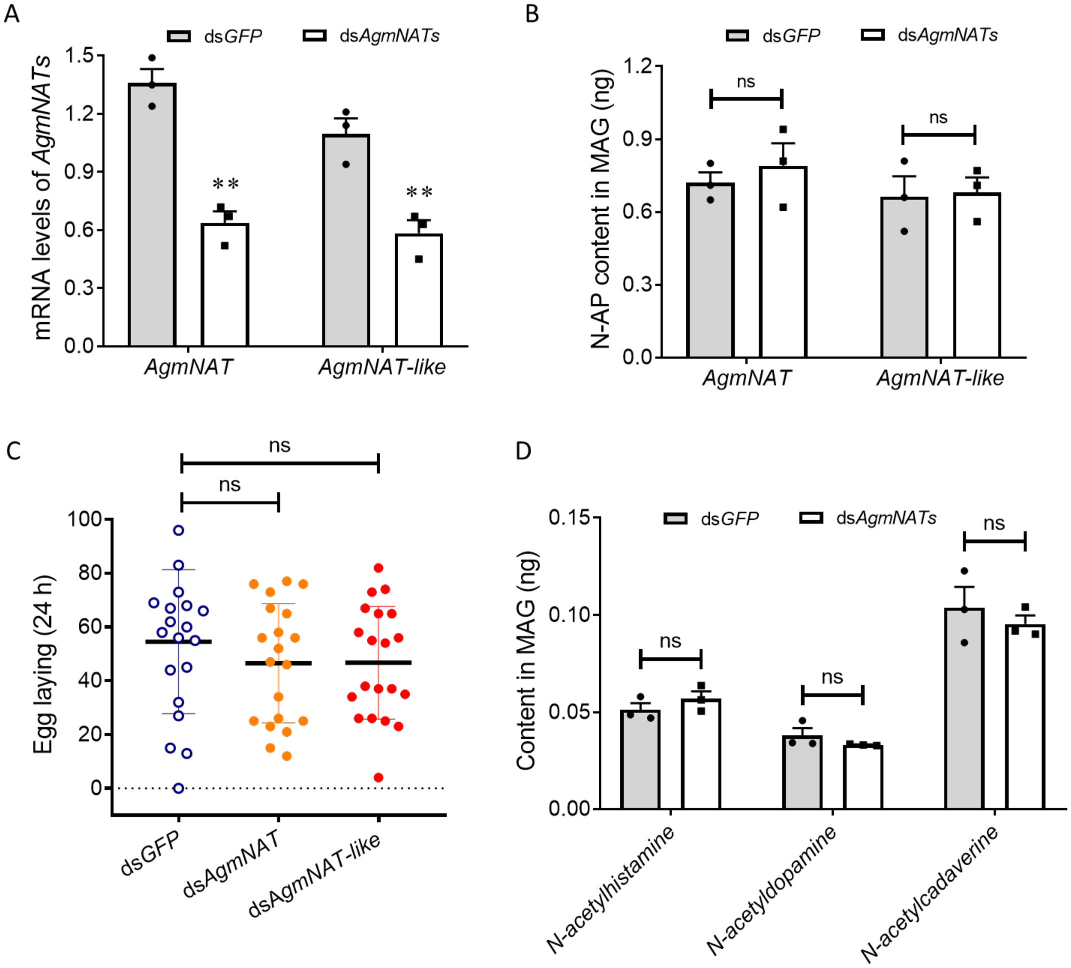


**Figure S3. Effects of AgmNAT knockdown on N-acetylated amine levels and female oviposition.** (A) Relative mRNA levels of AgmNAT and AgmNAT-like following individual RNAi. $n = 3$. (B) N-AP content in the MAG following individual knockdown of either gene, $n = 3$. (C) Egg laying over 24 h by females mated with RNAi-treated males. $n = 20$. (D) Contents of N-acetylhistamine, N-acetyldopamine, and N-acetylcadaverine in the MAG following simultaneous knockdown of both genes. $n = 3$. Data are presented as mean ± SD. Statistical significance was determined using Student’s *t*-test (A, B, and D) or one-way ANOVA followed by Dunnett's post hoc test (C). **, $P < 0.01$; ns, no significant.

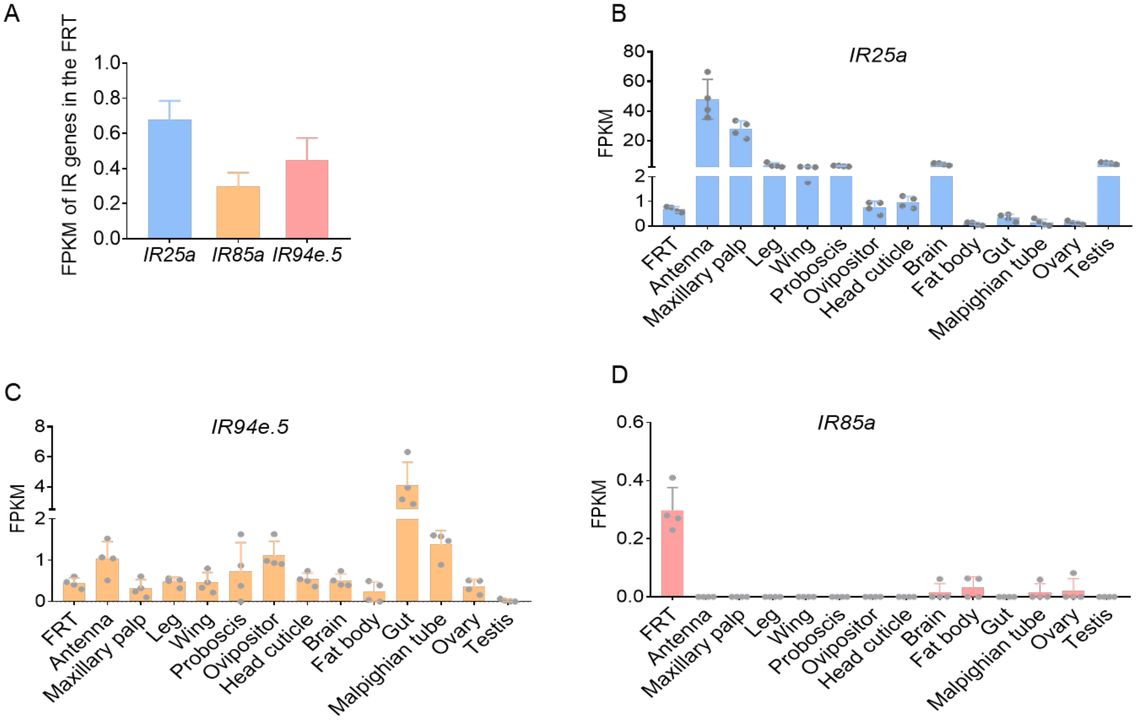



**Figure S4. Tissue expression profiles of *IR25a*, *IR85a* and *IR94e.5*.** (A) The expression profiles of *IR25a*, *IR85a* and *IR94e.5* in the FRT. (B-D) Expression profile *IR25a* (B), *IR94e.*5 (C) and *IR85a* (D) in different tissues. The FPKM values based on transcriptome data (1) were directly used to generate the expression profiles in the indicated tissues.

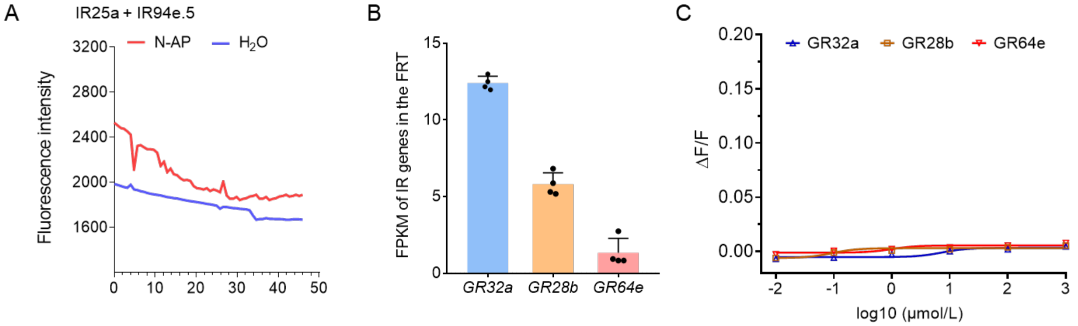


**Figure S5. Screening of N-AP receptors by in vitro calcium imaging.** (A) Calcium response in the HEK cells co-expressing IR94e.5 and IR25a activated by 10 µM N-AP or $H_2O$ as a control. Fluorescence signals were measured from six cells and are presented as mean values. (B) Expression of gustatory receptors in the FRT transcriptome. (C) Dose-response curves of HEK293 cells expressing GR28b, GR32a and GR64e in response to N-AP. Data points show mean values from three independent biological replicates with at least six cells for each.

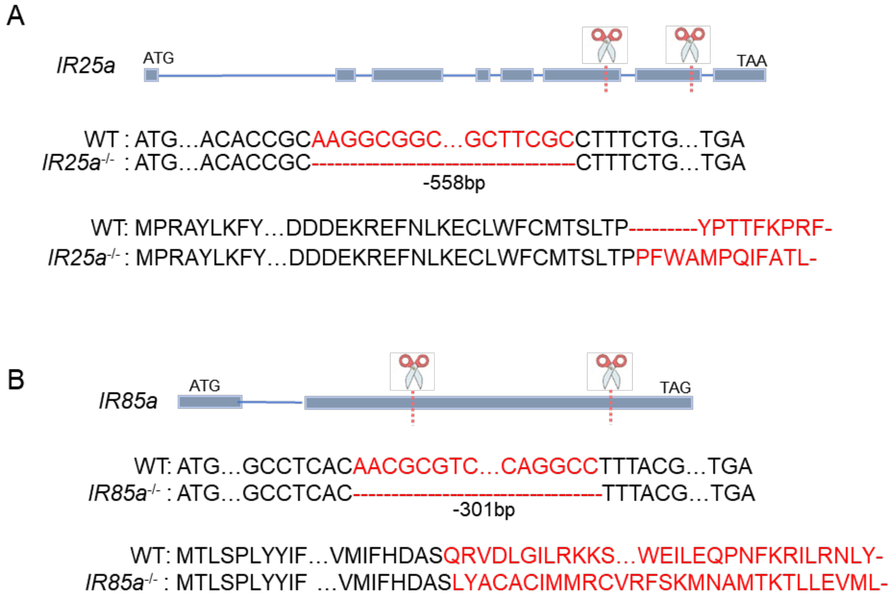


**Figure S6. CRISPR/Cas9-mediated gene editing strategy and mutant genotypes.** (A) The targeted mutagenesis of *IR25a* using CRISPR/Cas9 system. A 558 bp deletion introduced a premature stop codon, truncating the protein by 209 amino acids. (B) The targeted mutagenesis of *IR85a* using CRISPR/Cas9 system. A 301 bp similarly caused a premature stop codon and a 476 amino acid truncation. The gene structures, target sites within exons (indicated by scissors), and the wild-type and mutants sequences at the editing sites are shown.

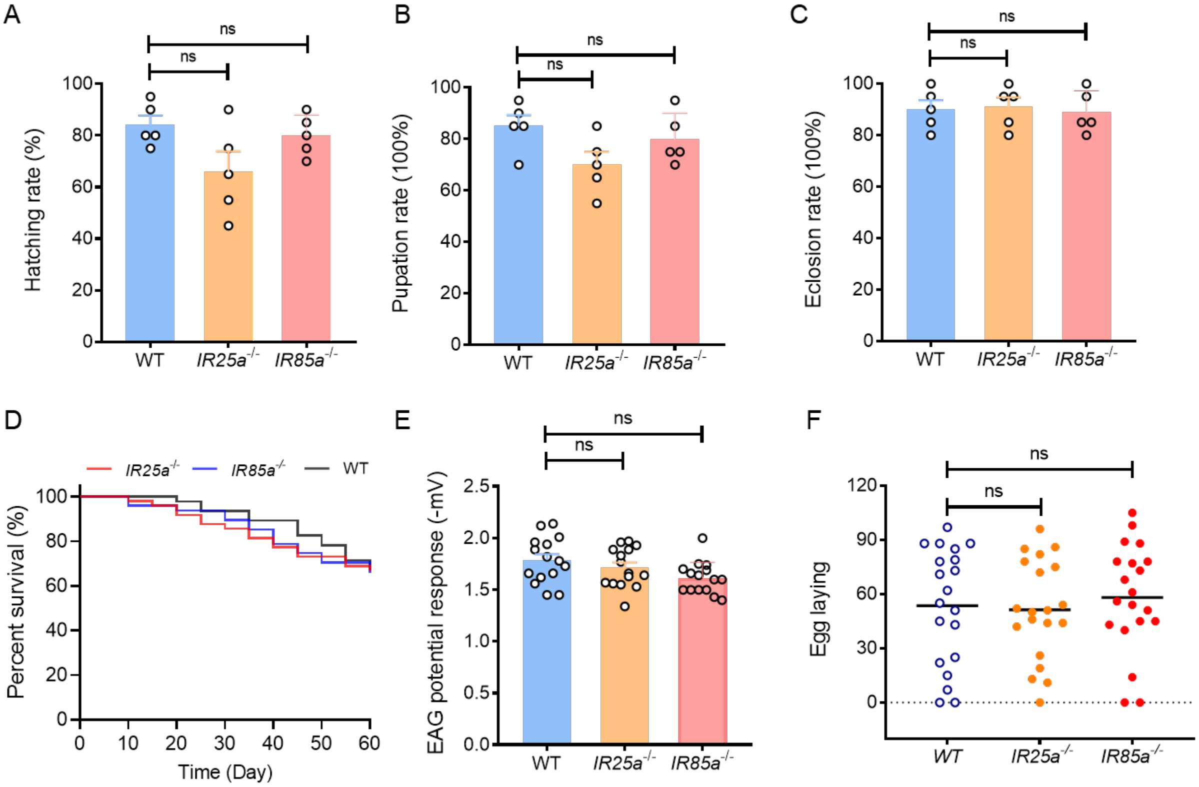


**Figure S7. Life-history traits of the *IR25a* and *IR85a* mutants.** (A) Hatching rate. (B) Pupation rate. (C) Eclosion rate. (D) Survival curves. (E) EAG responses of mated females to orange juice, $n = 15$. (F) Number of eggs laid by wild-type females after mating with mutant males, $n = 20$. Significant differences were analyzed by one-way ANOVA followed by Dunnett's post hoc test.

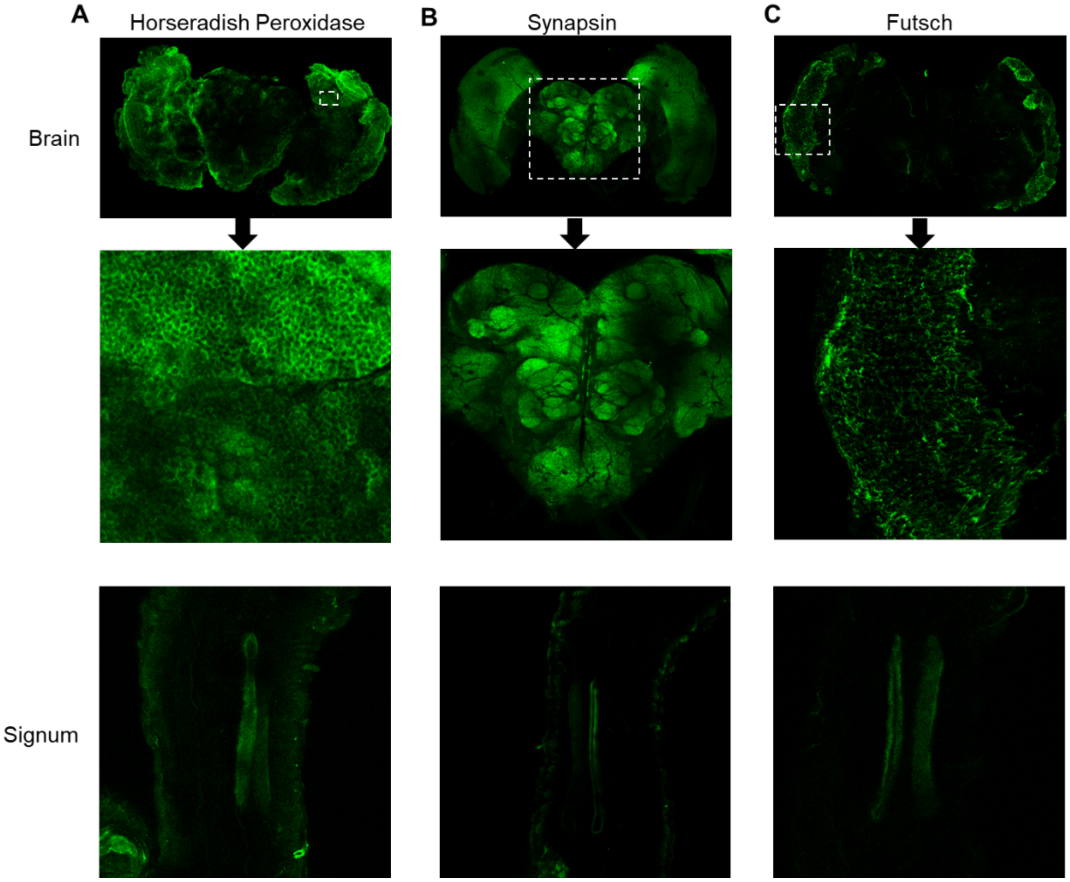


**Figure S8. Expression analysis of neuronal markers in the brain and signum in *B. dorsalis*.** (A) Fluorescent labeling of neuronal membranes in the brain and signum using anti-HRP (Horseradish Peroxidase) antibody. (B) Fluorescent labeling of synaptic regions in the brain and signum using anti-Synapsin antibody. (C) Fluorescent labeling of synaptic regions in the brain and signum using anti-Futsch antibody (22C10).

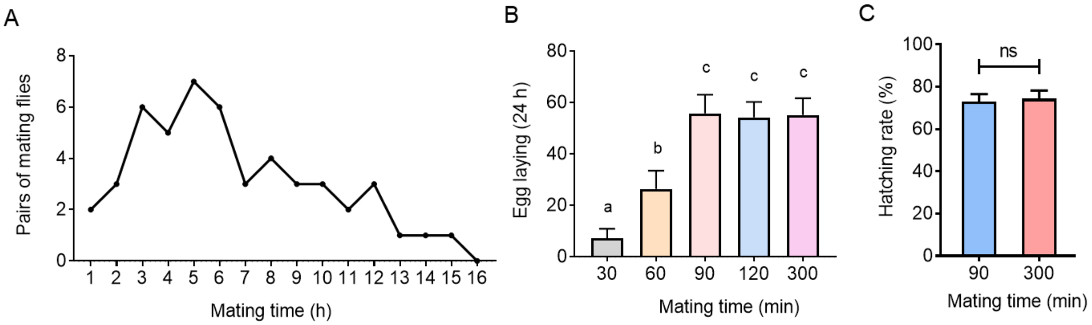


**Figure S9. Egg-laying and hatching rate of the *B. dorsalis* under different mating durations.** (A) Mating duration of *B. dorsalis*, $n = 50$. (B) Number of eggs laid by females under different mating durations. Significant differences were analyzed by one-way ANOVA followed by Tukey’s multiple comparisons test, different letters represent significant differences ($P < 0.05$), $n = 20$. (C) Egg hatching rates at different mating durations. The significant differences were analyzed by Student’s $t$ test, $n = 20$.

Table S1. Summary statistics of the RNA-seq data from FRT.

| Sample | Raw reads | Clean reads | Raw Base | Clean Base | Q30 (%) | GC (%) |
| --- | --- | --- | --- | --- | --- | --- |
| FRT-1 | 42495298 | 41542850 | 6.37 | 6.23 | 91.82 | 39.57 |
| FRT-2 | 41882934 | 40653836 | 6.28 | 6.10 | 92.61 | 40.11 |
| FRT-3 | 40154824 | 39109950 | 6.02 | 5.87 | 92.10 | 39.97 |
| FRT-4 | 40468882 | 39694654 | 6.07 | 5.95 | 92.35 | 40.12 |

1. Y. Y. Peng, et al., Ionotropic receptor 8a (IR8a) plays an important role in acetic acid perception in the oriental fruit fly, *Bactrocera dorsalis*. *J. Agric. Food. Chem.* **72**, 24207-24218 (2024).
